# Conductive materials prime partners for electric syntrophy

**DOI:** 10.64898/2026.12.20.775624

**Authors:** Konstantinos Anestis, Chiara Di Mattia, Amelia-Elena Rotaru

**Affiliations:** Department of Biology, University of Southern Denmark, Odense, Denmark

**Keywords:** direct interspecies electron transfer (DIET), conductive materials, methanogenesis, extracellular electron transfer (EET), syntrophy, cytochromes, *Methanosarcina*, *Geobacter*

## Abstract

Conductive materials accelerate methane production in anaerobic digesters and other methanogenic environments, and the gains are attributed to stimulation of direct interspecies electron transfer (DIET). No study has separated the effect of the material from that of the syntrophic partner. Here we compared the transcriptomes of *Geobacter metallireducens* and *Methanosarcina barkeri* grown in cocultures and monocultures with and without magnetite or granular activated carbon (GAC). Both materials accelerated syntrophic but not acetoclastic methanogenesis. In *G. metallireducens* the materials alone induced periplasmic and porin-cytochrome conduits and repressed the pilin genes. Cocultivation raised the same conduits further, while engaging few additional cytochromes, indicating that the materials prime the electron-donating partner for electric syntrophy. This preconditioning could contribute to the shorter lag phase of particle-amended cocultures. *M. barkeri* required few transcriptional changes for syntrophy, with its core methanogenesis genes unchanged. Cocultivation and GAC induced Co, Ni and Cu acquisition systems, consistent with a greater metal demand during electron uptake. Cocultivation also induced cell surface and extracellular proteins, suggesting cell surface rearrangements during syntrophic growth. Conductive materials therefore prime the bacterium for extracellular electron transfer and reshape the archaeon in a material-specific manner, challenging the assumption that they simply accelerate an existing DIET physiology.

## Introduction

Methane, produced in anaerobic environments by methanogens living in partnerships with bacteria, is a gas of global significance for carbon cycling^1^ and a valuable fuel recovered from engineered biotechnologies such as anaerobic digesters used for wastewater treatment^2^. In these syntrophic partnerships the efficiency of interspecies electron transfer can strongly influence process rates^3,4^.

Direct interspecies electron transfer (DIET) is an alternative to hydrogen- or formate-mediated syntrophy^5^. In DIET, electrons are transferred directly from electron-donating bacteria to electrotrophic methanogenic archaea through electrical cell-to-cell connections, bypassing diffusible intermediates^6,7^. DIET partnerships have been inferred to occur in diverse natural and engineered methanogenic environments^8–14^.

Conductive materials (CM) are increasingly used to stimulate these syntrophic associations, yet the mechanisms underlying their effects remain unresolved^15^. Conductive materials, including granular activated carbon (GAC) and magnetite, are widely reported to boost methane production and organic matter degradation, although neutral and inhibitory effects have also been reported^16–20^. These stimulatory responses are commonly attributed to DIET, although once a conductive particle mediates the exchange the cells are no longer in direct contact and the interaction is conductive particle mediated interspecies electron transfer (CIET) rather than DIET^21^. Yet, improved methanogenic performance alone cannot establish that the material accelerates the syntrophic metabolism, because some conductive materials accelerate the metabolism of certain hydrogenotrophic methanogens in pure culture, without any electric syntroph present^22^. Magnetite and carbon-based materials such as GAC also differ in conductivity, surface chemistry and redox behavior, so they need not act on a syntrophic partnership in the same way^23^. Separating the effect of the material on the interaction from its effect on each microbe in the partnership requires references in which each partner meets the material alone, which most studies do not include. What a conductive material does to the physiology of each partner, and whether the resulting association still runs on the conduits that define DIET, therefore remains open.

The syntrophic pair *Geobacter metallireducens* and *Methanosarcina barkeri* provides a tractable model for separating these effects. *G. metallireducens* exports electrons through electrically conductive pili and multiheme c-type cytochromes including multiple porin–cytochrome conduit systems whose use varies with growth conditions and electron acceptor^18,24,25^. Conductive materials have been proposed to partially replace some of these biological structures by providing alternative pathways for electron conduction^8,26^. *M. barkeri* is thought to accept extracellular electrons during DIET using membrane-associated redox systems that include Fpo and Hdr complexes^27^, and was recently shown to require surface bound extracellular nucleic acids for cathodic electron uptake^28^, nevertheless generally the electron uptake mechanism in cocultures and across different conductive interfaces remains poorly understood^29–31^. The transcriptional responses attributed to DIET in this pair were, however, defined against other cocultures, a H_2_-mediated coculture for the methanogen^27^ and a different partner for the bacterium^24^, so they report what distinguishes one syntrophic mode from another rather than what either organism does without a partner or without a particle.

Here we separate the effect of the conductive material from the effect of the partner. We compared the transcriptomes of *G. metallireducens* and *M. barkeri* in cocultures performing particle-free DIET, GAC-mediated CIET (gCIET) and magnetite-mediated CIET (mCIET), and in monocultures of each organism grown with and without each material. The monoculture references identify what each material does to each organism on its own, and the coculture comparisons identify what the partner adds. This design tests whether conductive materials accelerate an existing DIET physiology, as is generally assumed, or whether they act on each partner before any interspecies electron transfer takes place.

## Materials and Methods

### 2.1. Preparation of cultures and analytical methods

*Geobacter metallireducens* DSM 7210 and *Methanosarcina barkeri* MS DSM 800 were cultivated anaerobically in modified DSMZ medium 120 under an atmosphere of N_2_/CO_2_ (80:20, v/v) at 37 °C without shaking. *M. barkeri* monocultures were supplied with 10 mM sodium acetate. Cocultures of *G. metallireducens* and *M. barkeri* were supplied with 10 mM ethanol as the electron donor substrate. For conductive material amendments, magnetite or granular activated carbon (GAC; 8–20 mesh, Sigma-Aldrich, St. Louis, MO, USA) was added at 10 g L^-1^. *G. metallireducens* monocultures were grown with 10 mM ethanol as electron donor and 2 mM nitrate as electron acceptor.

All cultures were established in 120 mL serum bottles containing 50 mL medium and sealed with blue butyl rubber stoppers. Cultures were inoculated at 10% (v/v). Methane concentrations were measured using a Trace 1300 gas chromatograph (Thermo Scientific, USA) equipped with a TracePLOT TG-BOND Msieve 5A column, as previously described by Yee and Rotaru (2020).

Acetate was analyzed with a Dionex™ ICS-1500 Ion Chromatography system, using a Dionex™ IonPac™ AS15 IC Column. The eluent was a mixture of 1.4 mM NaHCO_3_ and 4.5 mM Na_2_CO_3_ detected on an electron capture detector (ECD) at 30 mA. Experimental metadata are summarized in Table S1.

### 2.2. Genome resequencing and assembly

The genomes of *G. metallireducens* DSM 7210 and *M. barkeri* MS DSM 800 were resequenced using Oxford Nanopore Technologies long-read sequencing to generate strain-specific reference genomes for transcriptomic analyses. Genomes were assembled de novo using Flye v. 2.9.2-b1786 and subsequently polished using Medaka v. 1.11.3. Details of DNA extraction, sequencing, genome assembly, and quality assessment are provided in the Supporting Information (Text S1).

### 2.3. RNA extraction and sequencing

Samples for RNA extraction were collected in exponential phase for both monocultures and cocultures, for the latter, we samples when they reached ∼5 mM methane in headspace (day 10 in magnetite cocultures, day 19 in GAC cocultures and day 62 in DIET cocultures), selected to represent comparable physiological states across treatments. A culture volume of 20 mL was harvested per replicate. RNA was extracted using the standard protocol for Monarch Total RNA Miniprep Kit (New England Biolabs, USA) with minor modifications: bead beating was performed at 6 m s^-1^ for 4 x 40s in Lysing Matrix E tubes (MP Biomedicals, USA). Gel electrophoresis using TapeStation 2200 and RNA ScreenTapes (Agilent, USA) were used to validate product integrity and purity of RNA extracts. RNA concentrations were measured using the Qubit RNA HS/BR Assay kit (Thermo Fisher Scientific, USA). RNA extracts were rRNA depleted using the Ribo-Zero Plus rRNA Depletion Kit (Illumina, USA), and the depleted extracts were purified using the standard CleanPCR SPRI beads (CleanNA, NL) protocol before further library preparation using the NEBNext Ultra II Directional RNA Library Prep Kit for Illumina (New England Biolabs). NEBNext Multiplex Oligos for Illumina were used for unique dual index (UDI) primer pair barcoding. Sequencing library concentrations were measured using Qubit HS DNA assay, and library DNA size was estimated using TapeStation with D1000 ScreenTape (Agilent, USA). The samples were pooled in equimolar concentrations and sequenced (2 *×* 150 bp, PE) on the Illumina NovaSeq 6000 platform (Illumina, USA). All kits were used as per the manufacturer’s instructions with minor volume modifications.

### 2.4. Transcriptome mapping and differential expression analysis

Forward and reverse cDNA sequencing reads were initially processed for quality and length filtering using Fastp v. 0.23.4 operated in paired-end mode^32^. Specifically, cDNA sequencing reads with a quality score below 20 (-q 20) were discarded, and reads shorter than 75 base pairs (-l 75) were removed to ensure high-quality data for downstream analysis. In addition to quality and length filtering, reads were trimmed to remove any residual Illumina adapter sequences (automatic detection mode). The quality-filtered reads were subjected to bioinformatic rRNA depletion using Ribodetector v. 0.3.1 to minimize the presence of residual ribosomal RNA (rRNA) sequences, which can constitute a significant amount of the total RNA and interfere with the analysis of other RNA sequences^33^. Processed reads were mapped against the reference genomes generated in this study (Section 2.2). The reference genome was indexed using STAR v2.7.11b, and in case of multiple genomes their concatenated reference was indexed. The filtered rRNA-depleted cDNA reads were mapped against the indexed database using STAR v2.7.11b^34^. Alignments were exported to coordinate sorted BAM files and mappings were quantified using the FeatureCounts package of SubRead v2.0.6^35^. Sequencing and mapping statistics are summarized in Table S2.

Further bioinformatic processing of cDNA read mapping was done via RStudio IDE (2023.12.1.402) running R version 4.4.1 (2024-06-14) and using the R packages: tidyverse (2.0.0), seqinr (4.2.36), ShortRead (1.62.0) and DESeq2 (1.44.0)^36^. Differential expression analysis was performed using the standard DESeq2 workflow. Global DEG counts and transcriptional program overlaps were calculated using the criteria of |log_2_ fold change| > 1.5 and adjusted p-value < 0.05. For the targeted analyses of individual genes, pathways and condition-specific transcriptional signatures we used the less stringent criteria of |log_2_ fold change| *≥* 1 and adjusted p-value < 0.05

Although read mapping, gene-level quantification, and differential expression analyses were performed using the genome assemblies generated in this study, genes are reported throughout the manuscript using the corresponding locus tags from the previously published reference genomes to facilitate comparisons with earlier studies. Complete differential expression results for all 15 pairwise comparisons are provided for *M. barkeri* (Table S3) and *G. metallireducens* (Table S4), including the corresponding locus tags from the previously published and newly assembled genomes.

### 2.5. Functional categorization of genes

Genes of *M. barkeri* were classified into five functional or localization-associated categories using annotations from the Integrated Microbial Genomes (IMG) database and previously published information. Genes involved in CO_2_-reducing and acetoclastic methanogenesis were selected following Holmes et al. (2018). Transmembrane proteins were identified using IMG annotations, whereas genes associated with protein synthesis and cofactor metabolism were selected based on COG categories J (translation, ribosomal structure and biogenesis) and H (coenzyme transport and metabolism), respectively. Putative cell-surface proteins were identified based on the presence of at least one of 19 selected archaeal cell-surface-associated Pfam domains. Genes could be assigned to more than one category. The complete gene sets, selection criteria and corresponding locus tags are provided in Table S6.

For each category and pairwise comparison, the proportion of differentially expressed genes was calculated relative to the number of genes with a valid adjusted p-value, using the criteria of |log_2_FC| > 1 and an adjusted p-value < 0.05. Relative transcriptional investment in each functional category was assessed by summing TPM values across all available genes within the category for each biological replicate.

## Results and Discussion

### 3.1. Conductive materials accelerate syntrophic methanogenesis

Conductive particles accelerated methane production from ethanol in cocultures of *Geobacter metallireducens* and *Methanosarcina barkeri*. Methane production was fastest with magnetite, followed by GAC (Fig. 1a). Particle-free DIET cocultures exhibited a ∼40-day lag phase, ∼30 days longer than that of cocultures supplied with GAC or magnetite. Conductive particles also increased the maximum methane production rate: magnetite-supported cocultures (mCIET) were 5.6-fold faster, whereas GAC-supported cocultures (gCIET) were 2.5-fold faster than particle-free DIET controls (Fig. 1b, p*≤*0.05). In contrast, neither GAC nor magnetite affected the maximum methane production rate of acetate-grown *M. barkeri* monocultures (Fig. 1c), and GAC in fact delayed their onset (Fig. S1), showing that these particles do not accelerate acetoclastic methanogenesis while they accelerate syntrophic methanogenesis (Fig. 1).

**Figure 1.**
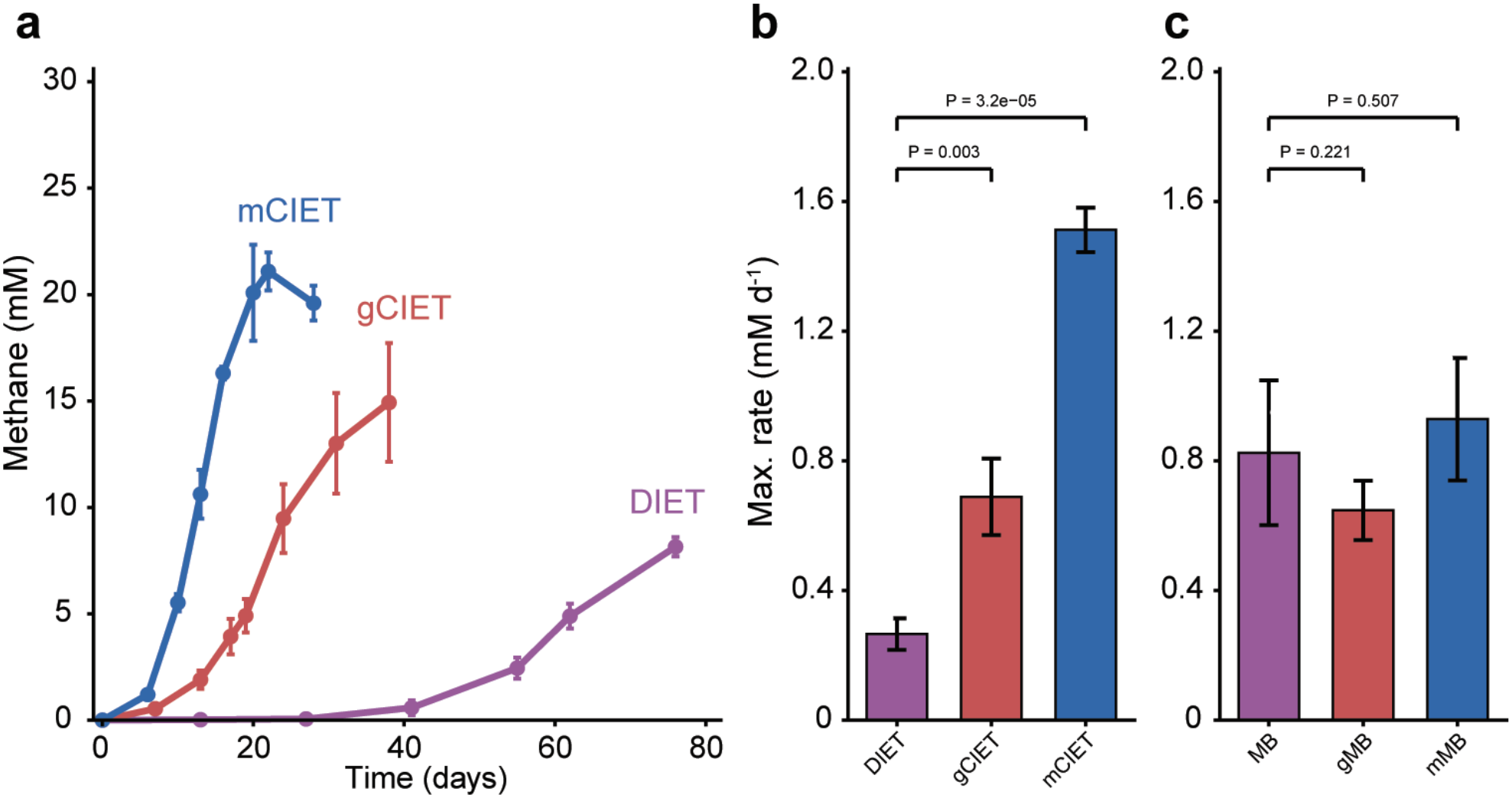
Methane production in *Geobacter metallireducens-Methanosarcina barkeri* cocultures and *M. barkeri* monocultures. **a,** Methane concentrations over time in cocultures of *G. metallireducens* and *M. barkeri* without conductive materials (DIET), with granular-activated carbon (GAC; gCIET) or with magnetite (mCIET). Values are means *±* standard deviation (SD; n=4 biological replicates). **b,** Maximum methane production rates in the cocultures, calculated from the steepest linear phase of methane accumulation: days 6-16 for magnetite/mCIET,13-24 for GAC/gCIET, and 55-76 for the particle-free DIET control. c, Maximum methane production rates in *M. barkeri* monocultures grown on acetate without conductive materials (MB), with GAC (gMB) or with magnetite (mMB), calculated from the steepest linear phase of methane accumulation. Values are mean *±* SD, n*≥*3 biological replicates. P values were calculated using two-tailed Welch’s t-tests.

A similar pattern, with magnetite supporting faster methanogenesis than GAC and both outperforming particle-free controls, has been observed in conductive-particle-dependent methanogenic communities derived from lake and marine sediments, on which non-conductive particles had no impact^9,12,13^. A stronger stimulation by magnetite than by GAC was proposed to reflect the higher conductivity of magnetite^12,13^. However, this pattern is not universal to methanogenic communities. For example, in anaerobic digester microbiomes, GAC has performed as well as or better than magnetite^37,38^, and in some cases has inhibited or provided little improvement over unamended controls^39,40^. In these microbiomes, methanogenesis may not be driven or limited by DIET, and therefore these studies do not necessarily contradict the stronger stimulation by conductive particles observed in DIET-dependent communities. To better understand these particle effects in our DIET coculture system, we next compared expression responses across three levels: i) responses to cocultivation, by comparing cocultures with the corresponding monocultures with and without particles; ii) particle-dependent syntrophic responses, by comparing conductive particle-supported cocultures (CIET) with particle-free DIET coculture controls; and iii) particle-specific responses magnetite-CIET (mCIET) versus GAC-CIET (gCIET).

### 3.2. Global transcriptional responses to cocultivation and particle addition

Principal component analysis of global transcriptional profiles separated conditions primarily along PC1 (66.7%) in *G. metallireducens* and PC1 and PC2 (48.9% and 20.4%) in *M. barkeri*. In *G. metallireducens,* the particle-free monoculture (GM) separated clearly from the particle monocultures (gGM and mGM), which were close to each other. Cocultivation shifted PC1 values towards more positive, showing a response to cocultivation. So did the particles, GAC and magnetite, which shifted PC1 values towards more positive in monocultures and cocultures alike. In the three cocultures (DIET, mCIET and gCIET), *G. metallireducens* occupied distinct regions, indicating that the response was dependent not only on whether particles were present, but also on the type of particle. In *M. barkeri* monocultures, GAC and magnetite (gMB and mMB) lowered PC2 relative to particle-free controls (MB), but the two particle responses did not converge, with gMB showing the largest PC2 displacement. Cocultivation separated *M. barkeri* profiles from the corresponding monocultures less consistently than in *G. metallireducens*, with gMB falling within the PC2 range spanned by the cocultures. Among cocultures, only gCIET separated clearly from the other cocultures along PC1, whereas DIET and mCIET occupied a partly overlapping zone. The *M. barkeri* response was mostly dependent on the presence of GAC, while magnetite did not produce a coculture profile distinguishable from DIET. Hierarchical clustering of sample-to-sample Pearson correlations supported the overall transcriptional patterns observed in the Principal Component Analysis (PCA) (Fig. S3).

Differential expression analysis allowed us to distinguish transcriptional responses associated with cocultivation from those associated with conductive particles (Tables S3 and S4). In *G. metallireducens,* the cocultivation effect was strongest in particle-free controls with 1215 differentially expressed genes (DEGs) between monocultures and cocultures (Fig. 3a). This effect was smaller in the presence of GAC (509 DEGs) and smallest with magnetite (152 DEGs), so the transcriptional difference between monocultures and cocultures decreased progressively when conductive particles were present (Fig. 3a). Most interestingly, *G. metallireducens* upregulated fewer genes with the introduction of particles (552 up without particles, 115 up with GAC, 35 up with magnetite). Under mCIET this coincided with lower sequencing depth for *G. metallireducens* (Table S2). Quantitative PCR showed enrichment of *M. barkeri* relative to *G. metallireducens* at the sampling time point (Fig. S2), suggesting that magnetite-supported syntrophy was associated with a shift in coculture composition toward the methanogenic partner. Consequently, diminished *G. metallireducens* transcript abundance under mCIET likely limited detection of low-abundance genes while still permitting identification of strongly expressed and highly regulated genes.

*M. barkeri* showed a less extensive transcriptional response to cocultivation throughout. The largest responses to the transition from monoculture to coculture occurred in particle free and magnetite incubations (294 and 250 DEGs) and the smallest in the presence of GAC (98 DEGs). Across all conditions, only 56-89 genes were upregulated by cocultivation, suggesting that *M. barkeri* requires comparatively limited transcriptional induction to switch to syntrophic growth.

Examining the effects of particles on monocultures revealed organism specific patterns. In *G. metallireducens* monocultures, GAC and magnetite produced extensive transcriptional differences (900 and 1111 DEGs) relative to particle-free controls. Only 128 DEGs separated the two particle treatments from each other. *G. metallireducens* has a strong response to both particles, but it is less specific to the particle itself. *M. barkeri* in monoculture showed the strongest response in the presence of GAC (282 DEGs), which was almost halved on magnetite (139 DEGs), while 201 DEGs distinguished the two particle treatments from each other.

In cocultures, conductive particles elicited a smaller response in *G. metallireducens* than in monocultures (222 DEGs in gCIET, and 289 DEGs in mCIET vs particle-free DIET), while the number of DEGs distinguishing GAC from magnetite doubled in cocultures (231 DEGs) versus monocultures (128 DEGs) indicating increased particle-specific differentiation during cocultivation. In cocultures, *M. barkeri* showed nearly fivefold more DEGs in response to GAC than to magnetite (599 vs 122 DEGs), while 287 DEGs separated the two particle treatments. Also, *M. barkeri’s* response to GAC was larger in cocultures than in monocultures (599 vs 282 DEGs), suggesting its transcriptional response to GAC is strongly influenced by the interspecies interaction.

We next asked how much of the DIET-program persists in CIET interactions, and how much of the persistent core can be attributed to the particle-effects themselves (Fig. 3b–c; Fig. S4). In *G. metallireducens*, retention of the DIET-program was limited under mCIET (7%) and higher under gCIET (24.9%) (Fig. 3b). *M. barkeri* showed the opposite pattern: mCIET retained a substantial fraction of the DIET-program (49.3%), whereas gCIET retained only a small subset (4.4%) (Fig. 3b).

Of the retained genes, *G. metallireducens* shared most of the mCIET DEGs (78.8%) with the magnetite-program of monocultures, and about half of the gCIET DEGs (43%) with the GAC-program of monocultures. Because these responses were already present in monocultures with conductive particles, the materials appear to induce a general extracellular electron transfer (EET) response in *G. metallireducens,* possibly because both materials act as finite-capacity electron sinks for the organism^18,41,42^. Such pre-conditioning could contribute to the shorter lag phases of particle-amended cocultures (Fig. 1). One possible mechanism is that initially the particles act as capacitive electron acceptors^41,42^, becoming reduced during ethanol oxidation by *G. metallireducens*, while subsequent electron uptake by the methanogen regenerates their electron accepting capacity. This is consistent with the ability of *M. barkeri* to take up electrons directly from carbonaceous conductive surfaces in the absence of all hydrogenases^43^ or at potentials below those of hydrogenase-mediated uptake^29^. In this model, sustained ethanol oxidation would require continued removal of electrons from the conductive material by the methanogen once its intrinsic electron-accepting capacity becomes limiting.

*M. barkeri* behaved very differently. None of the *M. barkeri’s* genes retained under mCIET overlapped with the magnetite-program of the monocultures. The retained response was therefore entirely interspecies electron transfer/IET-specific. In contrast, 78.8% of the genes retained by gCIET overlapped with the GAC-program. GAC had a strong effect on *M. barkeri* expression in both monocultures and cocultures, consistent with the PCA separation (Fig. 2b).

**Figure 2.**
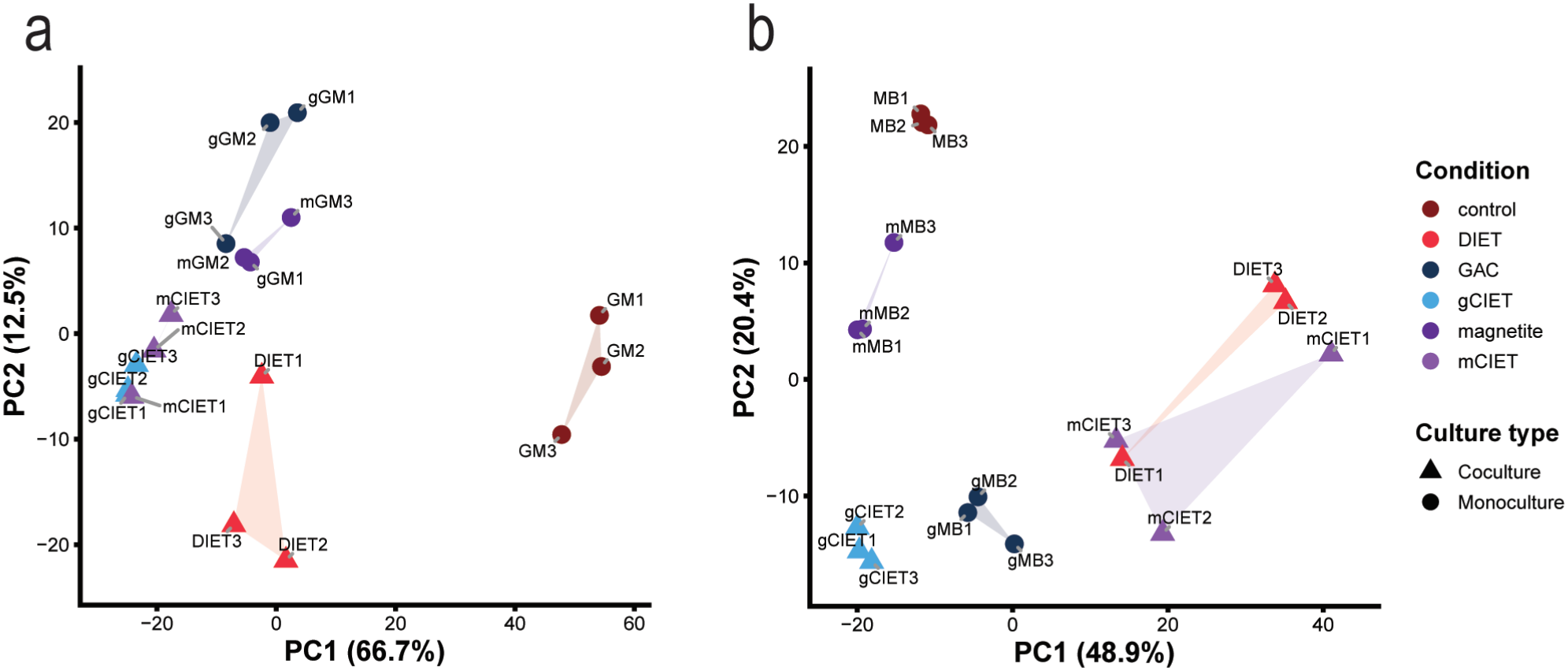
Global transcriptomic patterns in *Geobacter metallireducens* and *Methanosarcina barkeri* across monoculture and coculture conditions with and without conductive particles. **a-b,** Principal component analyses (PCA) of variance stabilized RNA-seq counts for **a,** *G. metallireducens* and **b,** *M. barkeri*. Circles represent monocultures and triangles represent cocultures. Shaded areas enclose biological replicates belonging to the same condition. Each condition comprised 3 biological replicates (n=3); some replicate points overlap. GM, *G. metallireducens* monoculture; gGM, *G. metallireducens* monoculture with GAC, mGM, *G. metallireducens* monoculture with magnetite; MB, *M. barkeri* monoculture; gMB: *M. barkeri* monoculture with GAC; mMB: *M. barkeri* monoculture with magnetite; DIET, *G. metallireducens – M. barkeri* coculture performing direct interspecies electron transfer in the absence of conductive particles; gCIET, coculture performing conductive particle mediated interspecies electron transfer via GAC; mCIET, coculture performing conductive-particle-mediated interspecies electron transfer via magnetite.

**Figure 3.**
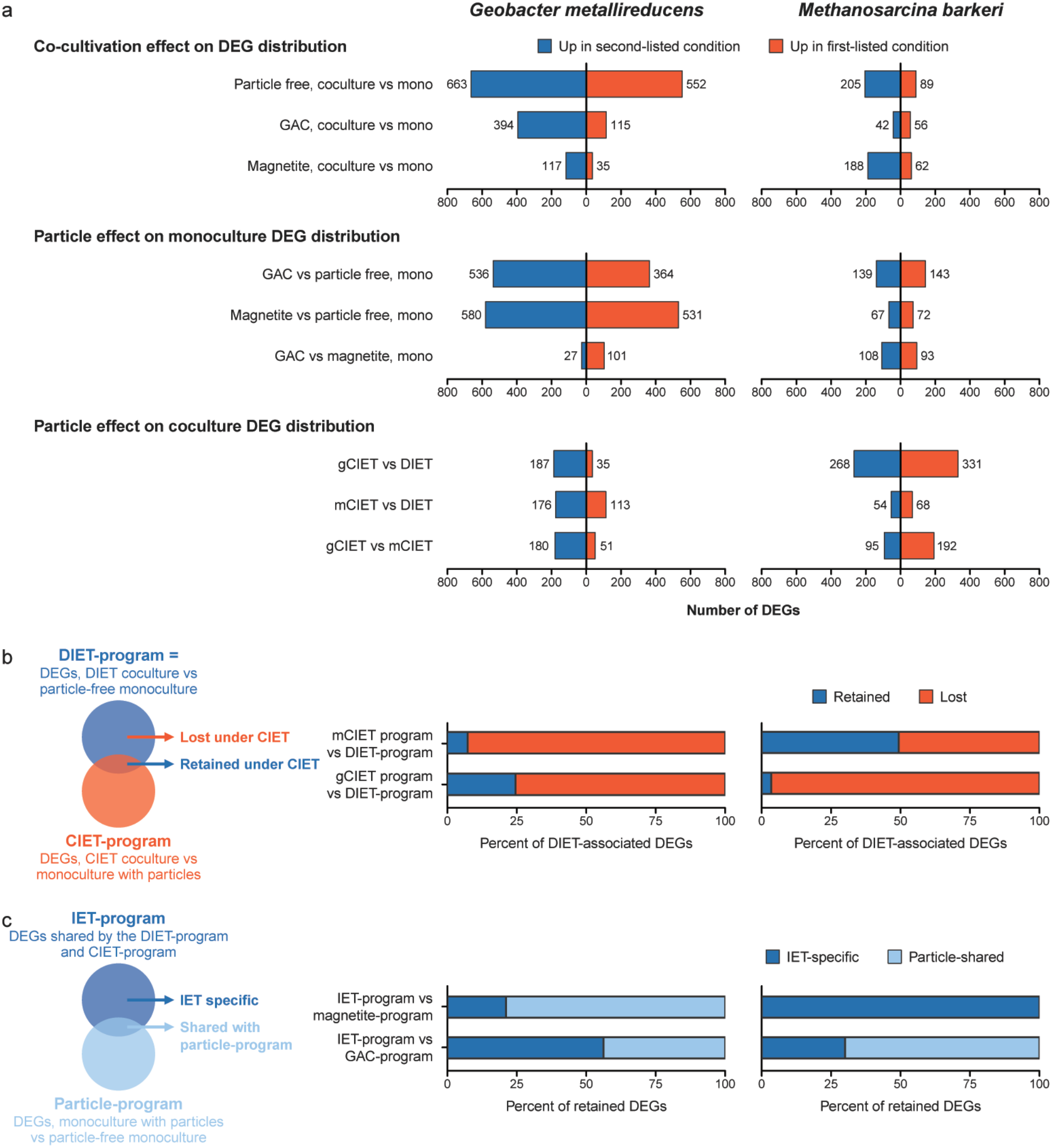
Differential expression and overlap of transcriptional responses in *Geobacter metallireducens* and *Methanosarcina barkeri*. (a) Number of differentially expressed genes (DEGs) across key pairwise comparisons (|log_2_FC| > 1.5, adjusted p-value < 0.05). Orange bars indicate genes upregulated in the first-listed condition, whereas blue bars indicate genes upregulated in the second-listed condition. (b) Proportion of DIET-associated DEGs retained or not retained under gCIET and mCIET. Each transcriptional program comprises DEGs between a coculture and its corresponding monoculture. (c) Proportion of retained DIET-associated DEGs shared or not shared with the corresponding material-induced transcriptional response in monocultures.

### 3.3. *G. metallireducens* responses to cocultivation with *M. barkeri* in the presence or absence of conductive particles

A core coculture response across DIET, gCIET and mCIET included 10 genes significantly more highly expressed in cocultures than in the control monocultures (Table S4). Of these, five genes were induced by cocultivation (2.3-7.3-fold change above control). These were not induced by conductive particles in monocultures. Their predicted roles are in transcriptional regulation (Gmet_0062, a transcriptional regulator), cell envelope modifications (Gmet_2016, an aminotransferase; Gmet_3486, a putative lipoprotein) and acetate activation (Gmet_3044, a acetyl-CoA:succinate CoA-transferase), while Gmet_3252 is a putative nuclease. Of the other five genes in the core response, two were multiheme cytochromes (Gmet_0910, PccF; Gmet_2902, a periplasmic cytochrome c7) and were induced by the conductive particles and then further by cocultivation. Interestingly, for these cytochromes the presence of the material alone was sufficient to elicit a similar response to that induced by DIET with a partner methanogen, so the conductive particles may prime *G. metallireducens* for interspecies electron transfer.

To gain further insights into how *G. metallireducens* responds to cocultivation and to conductive materials, we examined its extracellular electron transfer machinery (Fig. 4; Fig. S5). In *G. metallireducens*, electrons from ethanol oxidatation enter the inner membrane menaquinone pool via NADH and the Nuo-complex and via succinate dehydrogenase in the TCA cycle (Fig. 4a and b). From the menaquinone pool, electrons are passed to inner membrane multiheme cytochromes, whose use is expected to depend on the terminal electron acceptor, as in *G. sulfurreducens*: ImcH-like for high potential respiration, CbcL-like for lower potential respiration and CbcBA-like for very low potential respiration^44–46^.

**Figure 4.**
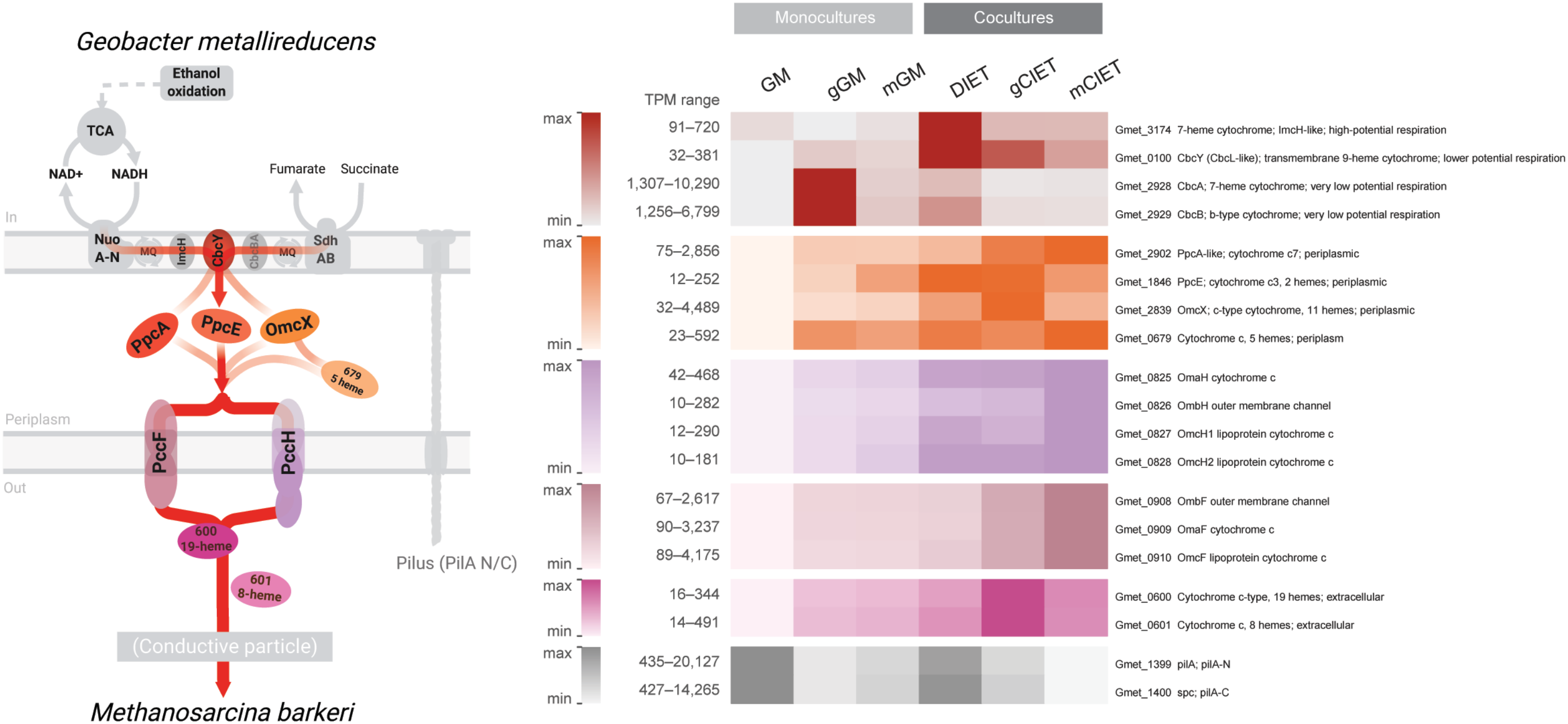
Model of extracellular electron transfer conduits in Geobacter metallireducens and expression of their components across conditions. Heatmap showing TPM expression values for selected *G. metallireducens* genes, including cytochromes, porin–cytochrome conduit components, and selected pilus-associated genes. TPM values were averaged across biological triplicates for each condition. Rows represent genes and columns represent conditions. Color intensity is scaled to the TPM range of each gene, indicated to the left of the heatmap.

Of the inner membrane multiheme cytochromes (MHCs) examined, the MHC predicted to be involved in lower potential respiration (Gmet_0100, CbcL/CbcY, ∼90% amino acid identity to CbcL/GSU0274 in *G. sulfurreducens*) was induced in DIET relative to the Control monoculture (FC = 2.2) and under gCIET relative to the GAC monoculture (FC = 2.32). Although it was slightly more highly expressed in mCIET than in the magnetite monoculture, this was not significant (FC = 1.42, padj = 0.575). The ImcH-like MHC (Gmet_3174, ∼81% amino acid identity to ImcH/GSU3259 in *G. sulfurreducens*) was induced only under gCIET relative to the GAC monoculture (FC = 2.05). In contrast, the very low potential respiration MHC, CbcBA (Gmet_2928 and Gmet_2929, ∼90% and ∼76% amino acid identity to CbcBA/GSU0593-GSU0594 in *G. sulfurreducens*) was significantly downregulated relative to the Control under all conditions (FC=-2.18 to −6.25) except in GAC monocultures (Table S4). These results suggest that under cocultivation with *M. barkeri*, *G. metallireducens* upregulates CbcL/CbcY (significantly under DIET and gCIET) and downregulates CbcBA, consistent with a shift towards lower potential respiration rather than very low potential respiration.

Electrons from CbcL/Y reach the periplasmic MHC pool, which includes a PpcA-like (Gmet_2902), a PpcE-like (Gmet_1846), an OmcX-like (Gmet_2839) as well as a pentaheme c-type cytochrome (Gmet_0679) (Table S4). Only the PpcA-like MHC was consistently upregulated in cocultures relative to the corresponding monocultures. PpcA was already upregulated by the conductive materials alone and cocultivation significantly increased its expression further, suggesting that PpcA-upregulation is primed by the conductive materials and enhanced by electron flow to a syntrophic partner. The PpcE-like and OmcX-like MHCs were upregulated under DIET (FC = 3.55 and 15.5 relative to the Control) and gCIET (FC = 2.64 and 4.59 relative to the GAC monocultures) but not under mCIET (FC = 0.72 and 1.30 relative to the magnetite monoculture; padj *≥* 0.6). The pentaheme cytochrome (Gmet_0679) was upregulated ∼3-fold in all conditions relative to the control, with no further increase in gCIET or mCIET relative to their respective monocultures. Thus, the periplasmic MHC pool responds to both conductive materials and the presence of a syntrophic partner. Finally electrons from these periplasmic cytochromes can reach the outer membrane MHC complexes – the porin cytochrome clusters (PCCs).

Of the three PCCs, PccH (Gmet_0826-Gmet_0828, within the Gmet_0825-Gmet_0828 cluster) and PccF (Gmet_0908-Gmet_0910) were induced during syntrophic growth relative to the corresponding monoculture controls (Fig. 4b, Table S4). PccH induction was strongest during DIET, where all genes of the cluster were significantly induced (FC = 2.57-3.53), and weaker under CIET (gCIET and mCIET, FC = 1.45-2.47, significant in three of six cases). PccF showed the most consistent induction, all three genes significantly induced under all three syntrophic conditions (FC = 1.69-2.77). In contrast, relative to the control, PccG was strongly repressed during DIET, gCIET and mCIET (10.7 to 418.6-fold) and by GAC and magnetite alone (17.4 to 150.5-fold). Our data are therefore not consistent with Holmes et al (2022), who concluded that PccH was not important for DIET and that PccG was more important for DIET with *Methanosarcina*. However, our data agree with the whole-cluster deletion study by Zhuo et al 2024, in which loss of PccH abolished DIET with *M. barkeri,* loss of PccF diminished it, and loss of PccG had little impact on DIET, although increased PccG expression may compensate when both other clusters are deleted.

Beyond the Pcc conduits, two adjacent *G. metallireducens* genes, Gmet_0600 and Gmet_0601, encoding extracellular MHCs with 19- and 8-heme binding motifs, respectively, were upregulated in gCIET cocultures relative to GAC monocultures (FC *≥*2.25). In mCIET cocultures, neither gene differed significantly in expression from its level in magnetite monocultures (padj *≥* 0.73). Only the octaheme MHC (Gmet_0601) was also upregulated in DIET cocultures (FC = 3.50) and in monocultures amended with either conductive material (FC*≥* 2.24), both relative to the particle-free control. These patterns suggest that both extracellular MHCs contribute to gCIET, whereas the octaheme MHC also responds to particle-free DIET and to conductive particles alone.

Furthermore, *G. metallireducens* possesses e-pili on its cell surface, which are considered crucial for EET^47^. Nevertheless, the e-pili genes (pilA-N/Gmet_1399, pilA-C/Gmet_1400) were underexpressed relative to the control in monocultures with particles (FC *≤* −15.6 for Gmet_1399 and FC *≤* −13.6 for Gmet_1400) and in all cocultures (FC = −6.3 to −346.7). Relative to the respective monoculture control, cocultivation repressed both genes more strongly in mCIET (FC = −22.3 and −18.2), less strongly in DIET (FC = −7.2 and −6.3), and not at all in gCIET (padj *≥* 0.20) (Table S4).

The conductive materials alone induced fewer of these 16 MHCs (5 with GAC and 7 with magnetite) than cocultivation (9 under DIET, 10 under gCIET, and 8 under mCIET). All 5 GAC-induced MHCs were also induced under DIET and both CIET conditions. CIET cocultivation with both conductive materials further increased the expression of *ppcA*, while cocultivation with magnetite increased the expression of PccF, and cocultivation with GAC of OmcX and Gmet_0601 (FC > 2, relative to the corresponding monoculture; Table S4). Apart from PccG, repressed under all conditions including particle-free DIET, we observed no downregulation of outer-membrane or extracellular MHCs in the presence of conductive particles. Conductive particles like GAC can compensate for poorly conductive e-pili^47^, magnetite for the absence of an extracellular MHC (OmcS) but not for e-pili^26,42^, and in another Geobacter, *G. sulfurreducens*, the expression of the extracellular MHC OmcS was repressed by magnetite^26^. Thus we assumed that extracellular MHCs would be also repressed in *G. metallireducens*. However, in our wild type *G. metallireducens,* conductive particles alone repressed the e-pili genes, but there was no repression of other outer surface MHCs. Instead the materials alone induced two of the outer surface MHCs, OmcF and Gmet_0601, consistent with priming this wild type *Geobacter* for cocultivation. This supports a modular organization of the *Geobacter* EET network in which different conduits are recruited depending on the electron-accepting interface.

### 3.4. *M. barkeri* responses to cocultivation with *G. metallireducens* in the presence or absence of conductive particles

We previously identified *M. barkeri* genes associated with direct interspecies electron transfer (DIET) by comparing DIET cocultures with cocultures relying on H_2_-mediated interspecies electron transfer (HIT)^27^. However, that study did not include an acetate-grown monoculture against which to assess the specificity of the DIET response. Such a control is particularly relevant because, during DIET with an ethanol-oxidizing partner, approximately two thirds of the electron equivalents reaching the methanogen are expected to arrive as acetate and one third by direct electron transfer^48^. Here, we compared the transcriptome of *M. barkeri* in DIET cocultures with that of acetate-grown monocultures, in the presence or absence of conductive particles, and tested for differential expression with DESeq2 (Table S3).

Of the 646 genes with *≥*2-fold higher mean RPKM in DIET than in HIT^27^, 616 were also present in our DIET dataset, but only 34 (5.5%) were higher in DIET, whereas 57 (9.3%) were higher in acetate-grown cells, while 525 (85%) genes were not differentially expressed between DIET and acetate (Table S3). Therefore, the broader patterns reported before were not observed against an acetate-grown *M. barkeri*. For example, transmembrane and surface protein genes, were overrepresented in DIET versus HIT^27^, but less represented in DIET versus acetate controls (26.8% up in DIET vs. 39.1% up in control, p = 0.008; 1.2% up in DIET vs. 5% up in control; p = 0.037 Fig. S6). Protein synthesis and methanogenesis genes, previously lower in DIET and attributed to faster growth of the HIT coculture, remained largely unchanged (98% and 95% not differentially expressed, respectively; Fig. S6) in DIET versus acetate. In fact, no gene of the acetoclastic methanogenesis pathway was differentially expressed between the two conditions (Fig. S7). This suggests that cultures in both conditions were sampled at comparable growth and metabolic state. Thus, when comparing against an acetate reference culture, most genes previously reported as highly expressed during DIET were expressed at similar levels in acetate-grown *M. barkeri* cells and are therefore not DIET specific.

Because electrons arriving from a partner syntroph or a conductive particle must cross *M. barkeri*‘s cell surface, we examined the genes encoding its surface structures (Fig. 5). *M. barkeri’s* first point of contact with the extracellular environment is the methanochondroitin capsule, a surface coat of ∼70 nm on individual cells and up to 400 nm between adjacent cells^49,50^. Although we recently showed that cells are also coated in small extracellular nucleic acids, predominantly eRNAs, which are required for electron uptake from a cathode^28^ and that cathode-grown cells accumulated transition metals, like Co and Cu^49^, we do not know how they contribute to interspecies interactions. Neither methanochondroitin synthesis nor extracellular nucleic acid release yet has a defined set of genes that can be followed by transcriptomics, so their contributions can neither be accounted for nor discounted here. Metal transport, on the other hand, is encoded by specialized transporters whose transcripts this approach can capture.

**Figure 5.**
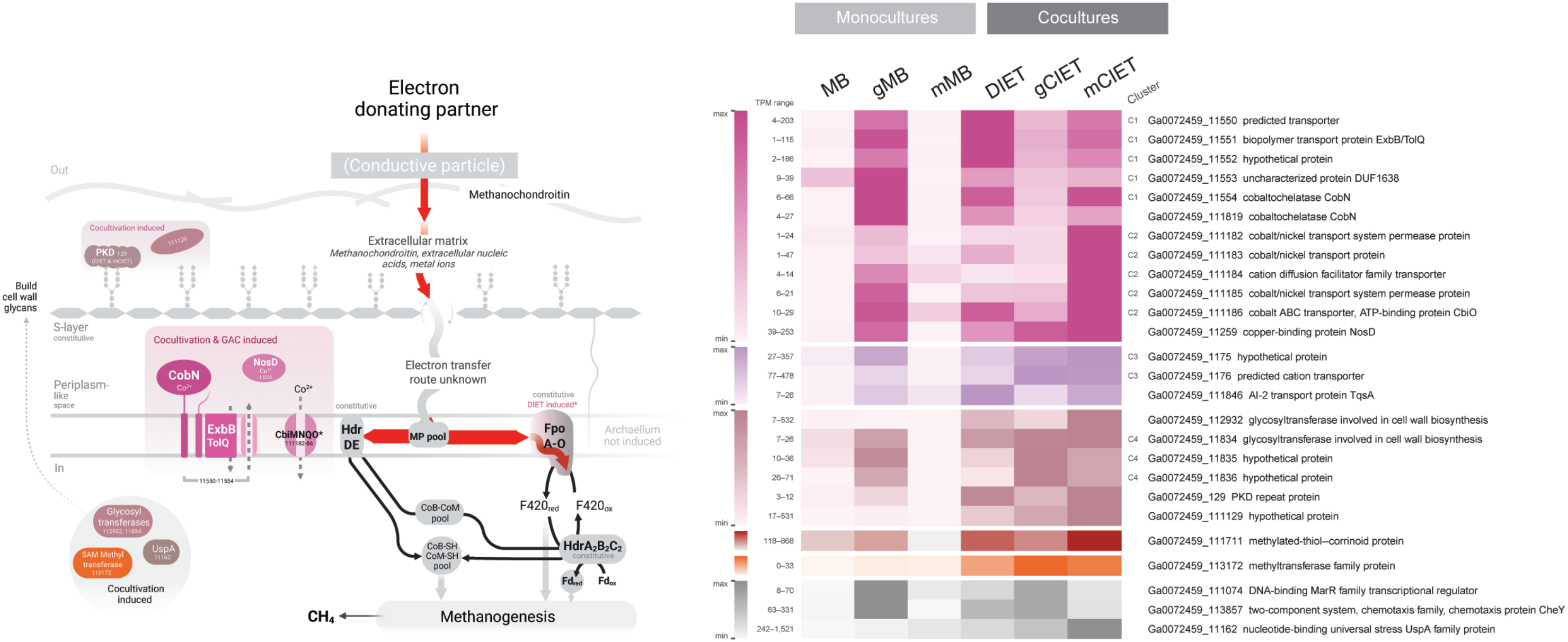
Model of extracellular electron uptake conduits in *Methanosarcina barkeri* and expression of its components across conditions. Heatmap showing TPM expression values for selected *M. barkeri* genes encoding cell surface constituents. TPM values were averaged across biological triplicates for each condition. Rows represent genes and columns represent conditions. Color intensity is scaled to the TPM range of each gene, indicated to the left of the heatmap.

Several cell surface and extracellular proteins were induced by cocultivation, including a PKD-repeat protein with a Ca-binding motif (Ga0072459_129), and a hypothetical protein with a predicted signal peptide (Ga0072459_111129). Two glycosyltransferases that build cell wall glycans were induced as well, one only in cocultures (Ga0072459_112932), and the other in cocultures and by GAC alone (Ga0072459_11834). Metal-transporting systems were induced both by co-cultivation and by GAC, including the ExbB/TolQ-CobN cluster (Ga0072459_11550-11554), the Co^2+^/Ni^2+^ transporter CbiMNQO (Ga0072459_111182-111186), and a surface copper-binding protein of the NosD family (Ga0072459_11259). The expression of genes for the main S-layer proteins remained abundant in all cultures, with gene specific responses tracking the materials (see section 3.5). Transcripts for the PKD-repeat protein, the glycosyltransferase Ga0072459_11834, one component of the ExbB/TolQ–CobN cluster, a second CobN, and two CbiMNQO components were also more abundant during DIET than during HIT in the Holmes et al. (2018) dataset. These results suggest that cocultivation leads to glycan and cell wall remodeling, whereas Co and Cu acquisition systems responded to cocultivation and GAC, but not to magnetite. The two metals, Co and Cu, were also enriched on cathode-grown cells^49^, connecting this response to a possible increased metal demand during extracellular electron uptake.

The electron transfer route from the extracellular matrix to the methanophenazine pool in the cell membrane remains unknown. FpoA-O and HdrABC complexes have been considered central components of DIET-associated electron flux, linking methanophenazine oxidation to F_420_ reduction, with the reduced F_420_ in turn able to reduce ferredoxin and CoM-S-S-CoB^27^. Furthermore, HdrDE could link methanophenazine oxidation directly to CoM-S-S-CoB reduction as proposed for *M. acetivorans*^51^. HdrDE and HdrA_2_B_2_C_2_ were constitutively highly expressed across all our conditions including in acetate monocultures, with *hdrC2* decreasing under gCIET (Fig. S7; see section 3.5). Among the complexes previously implicated in DIET by their higher expression in DIET versus HIT (Holmes 2018), only Fpo was also upregulated in DIET versus acetate controls, whereas it was repressed under gCIET and unchanged under mCIET (Fig. S7; See section 3.5).

The genes for building the membrane carrier pool itself behaved differently in the three cocultures. *M. barkeri* uses methanophenazine as its membrane electron carrier and contains neither ubiquinone nor menaquinone^52^. Holmes et al. (2018) therefore proposed that genes annotated by homology to bacterial ubiquinone/menaquinone C-methylases (UbiE) might contribute to methanophenazine biosynthesis. Six of these methylases were more highly expressed during DIET than during HIT and taken as evidence for increased methanophenazine production. Two of them (Ga0072459_11398 and Ga0072459_11983) were repressed 7.4- to 10.0-fold during DIET relative to the acetate monoculture control, as was a third homolog (Ga0072459_113347, 11.1-fold). Three homologs were repressed in mCIET vs the magnetite monoculture (Ga0072459_11398, Ga0072459_113347 and Ga0072459_113351, 5.5- to 11.3-fold). In gCIET, none of the homologs was repressed relative to controls (particle free or GAC). Instead, Ga0072459_112001 was 4.0-fold upregulated in gCIET vs the particle-free control. Support for increased methanophenazine production during DIET therefore rests on the choice of reference culture (HIT or monocultures). The pathway for methanophenazine synthesis has not been identified, so what these enzymes act on remains unresolved.

We also examined the hydrogenases of *M. barkeri*. Hydrogen cycling occurs in *M. barkeri* even during nonhydrogenotrophic growth e.g., growth on acetate^53^. Since two thirds of the DIET electrons arrive as acetate, we anticipate that the hydrogenases remain constitutively expressed in DIET cocultures when compared to acetate monocultures. Indeed, Ech, the membrane-bound ferredoxin-dependent hydrogenase, was constitutively expressed across all conditions both in acetate controls with and without particles and in coculture incubations with and without particles. Similarly, Frh was expressed at similar levels under all conditions, with no subunit changing consistently. On the other hand, the methanophenazine hydrogenase, Vht, was abundant in all conditions, with a DIET specific increase above acetate controls of the large and cytochrome b subunits (Fig. 5, Fig. S7). Previous work on *M. barkeri,* implicated Vht in electron uptake from a cathode using a Δ*vhtGAC* mutant^54^. However, its significance in electron uptake should be considered with a caveat especially since even soluble substrate growth was impaired with other labs reporting that Vht is essential for *M. barkeri’s* methanogenic growth independent of substrate^55^. Our previous comparison of DIET versus HIT grown *M. barkeri* cautioned that hydrogenase transcripts do not distinguish the DIET from the HIT mode^27^ and here Ech and Frh were likewise uninformative against an acetate reference, with only Vht responding under DIET (Fig. S6).

Whether these electrons arrive through the hydrogenases or through Fpo, once they have reduced F_420_, and consecutively ferredoxin and CoM-S-S-CoB, all the methanogenesis steps that require reducing power are ready to be initiated, including the CO_2_ reduction by Fmd (formylmethanofuran dehydrogenase complex). Different *fmd* operons became upregulated depending on the condition: complex III under gCIET (3.7-9.4-fold versus acetate control) and under GAC (2-8.9-fold versus control, in three of four subunits), and complex I under mCIET (2-2.8-fold), with magnetite alone giving a partial response that did not reach significance (1.5-1.7-fold, *n.s.*) (Fig. S7). Both complexes were constitutively expressed during DIET and on acetate. Because Fmd catalyzes the initial CO_2_ activation step, this pattern suggests increased electron flow into the CO_2_-reduction pathway under CIET conditions, consistent with the higher methanogenesis rates measured under those conditions. In contrast, the downstream methanogenesis genes *mtr*, *ftr* and *mer* remained unchanged in every condition (Fig. S7). This agrees with previous work showing that core methanogenic enzymes are often relatively stable across electron donors, whereas regulation may occur more strongly at the level of electron input and redox balancing^56^.

### 3.5. Condition specific transcriptional signatures

We next asked which genes each partner consistently upregulated across all three modes of interspecies electron transfer (IET) above all controls (Fig. 6, Table S5). We compared each coculture (DIET, gCIET, mCIET) with each of the three monocultures (control without particles, GAC and magnetite). We followed the rule that each gene had to show a twofold induction in cocultures relative to monocultures, with every coculture replicate above the means of the monoculture controls. Only one gene in *G. metallireducens* and two in *M. barkeri* met this rule across all nine comparisons. The *G. metallireducens* gene was annotated as a nuclease (Gmet_3252). A second gene in *G. metallireducens*, annotated as an acetyl-CoA:succinate CoA-transferase (Gmet_3044) met the rule in eight of the nine comparisons; the exception was gCIET compared against magnetite, which passed the twofold threshold at 2.2-fold but had a padj of 0.052. The two *M. barkeri* genes were annotated as a cell wall glycosyltransferase (Ga0072459_112932) and a methyltransferase family protein (Ga0072459_113172).

**Figure 6.**
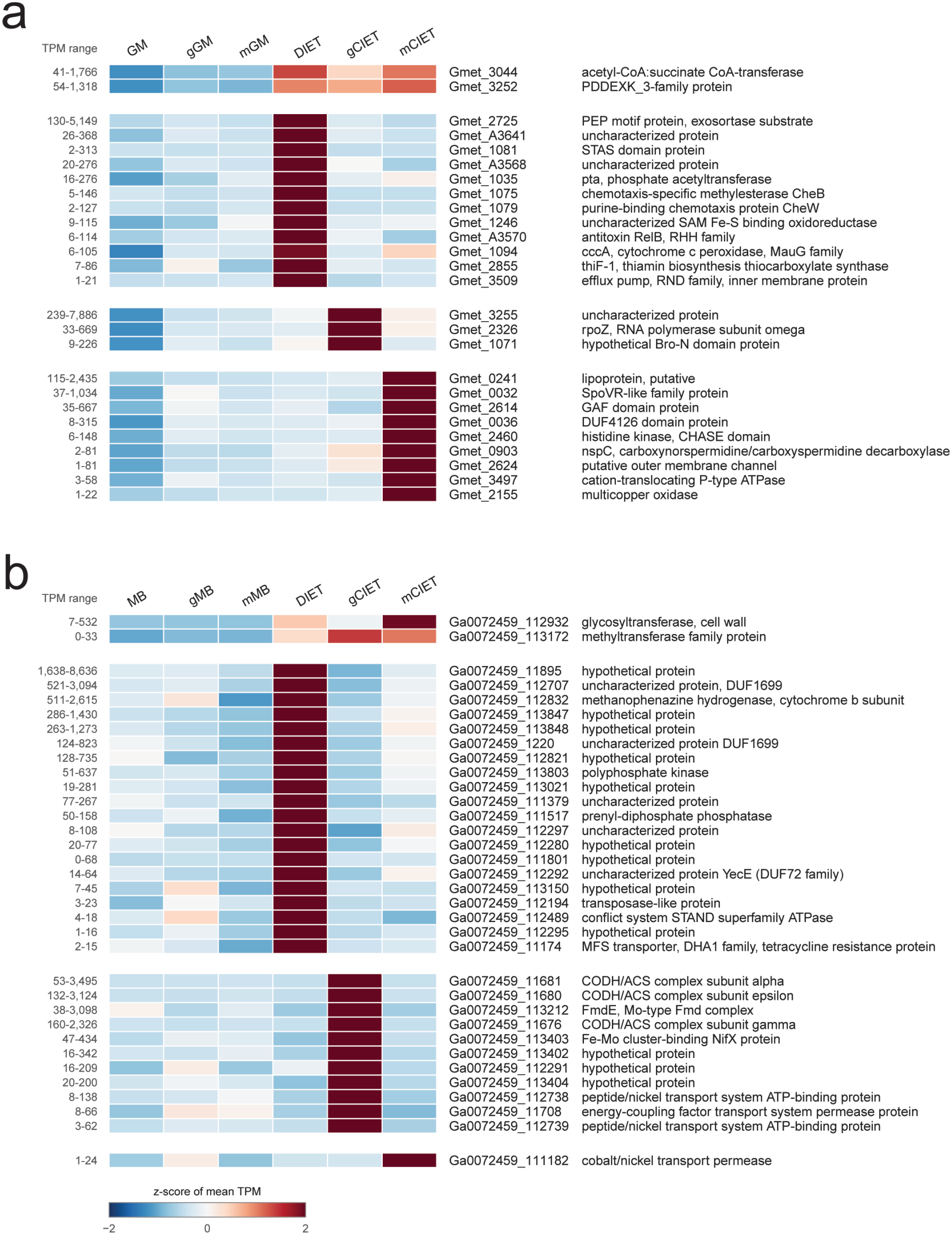
Condition-specific transcriptional signatures of (a) *Geobacter metallireducens* and (b) *Methanosarcina barkeri* across all six experimental conditions. TPM values were averaged across three biological replicates per condition and standardized separately for each gene. Colors represent z-scores of mean TPM values across the six conditions. Genes are grouped according to their preferential expression in all cocultures, DIET, gCIET, or mCIET. TPM ranges, reference locus tags, and functional annotations are indicated for each gene.

#### 3.5.1. DIET transcriptional signatures

When comparing DIET cocultures against all others, we identified 12 genes preferentially expressed in DIET-grown *G. metallireducens* and 20 in DIET-grown *M. barkeri* (FC *≥* 2, with every DIET replicate above the mean of the other five conditions; Fig. 6; Table S5).

In *G. metallireducens*, three of the 12 genes preferentially expressed in DIET lie in the same chemosensory cluster: *cheB* (Gmet_1075), *cheW* (Gmet_1079) and a predicted STAS domain protein (Gmet_1081). Their higher expression raises the possibility that *G. metallireducens* relies more on chemotaxis to locate its methanogenic partner during particle-free DIET than during gCIET and mCIET. An additional three genes are encoded on the 13.8 kb plasmid pMET1 (Gmet_A3568, Gmet_A3570 and Gmet_A3641). A very highly expressed gene was Gmet_2725, annotated as a PEP-motif protein, a substrate of exosortase (∼5000 TPM in DIET, compared to <700 TPM in all other conditions). We hypothesize that sorting this protein to the cell surface helps *G. metallireducens* interact with its methanogenic partner. Two other genes specifically upregulated in DIET may reflect differences in electron transfer and energy conservation: a cytochrome *c* peroxidase (*cccA*, Gmet_1094, 2.7-fold vs contro) and a phosphate transacetylase (*pta*, Gmet_1035, 3-fold vs control). The cytochrome *c* peroxidase was previously shown to be induced in *G. metallireducens* when the partner was *M. barkeri* but not *G. sulfurreducens*^24^; The phosphate transacetylase channels acetyl-CoA towards acetyl-phosphate, which the next enzyme in the pathway, acetate kinase (*ackA*, Gmet_1034) converts to acetate with the gain of ATP by substrate level phosphorylation^57^.

In *M. barkeri*, 14 out of the 20 genes that were preferentially expressed in DIET encoded proteins of unknown function, including two DUF1699-family proteins (Ga0072459_112707 and Ga0072459_1220). Ga0072459_111801, a hypothetical protein, showed the highest differential expression, 75-fold higher in DIET relative to control. In our previous study^27^, Ga0072459_111801, another hypothetical gene (Ga0072459_11895) and *vhtC* (Ga0072459_112832) were all more highly expressed in HIT than in DIET, limiting their use as transcriptional markers for DIET (Table S3).

DIET grown *M. barkeri* expressed a polyphosphate kinase, *ppk1* (Ga0072459_113803) 5.2-fold above control, and *≥*3.4-fold above each of the other four conditions. In *Methanosarcina* mazei *ppk1* was linked to a shift from starvation to phosphorus abundance state^58^. In *M. barkeri* we did observe intracellular phosphorus accumulation when grown on acetate^49^, although its chemical form remains unresolved. Polyphosphates are polymers shown to buffer intracellular phosphate and maintain ATP homeostasis^59^ and have been suggested to respond to fluctuating redox potentials acting as buffers in energy metabolism under changing redox conditions^60–62^. We hypothesize that during particle-free DIET, electron delivery from *Geobacter* fluctuates so *Methanosarcina* experiences intermittent bursts of electrons from its partner. It is possible these bursts of potential energy lead to ATP being generated in *M. barkeri* at a rate higher than the cell can invest in growth and maintenance. So cells may opt to use ATP to synthesize polyphosphates, and store them for downstream energy expenses when the electron supply dwindles. In gCIET and mCIET cocultures, GAC and magnetite could temporarily store electrons received from ethanol oxidation acting as finite electron sinks^63,64^. If conductive particles buffer fluctuations in electron delivery could reduce the need for an intracellular energy storage and could explain the lower expression of *ppk1* in both particle-amended cocultures relative to DIET.

#### 3.5.2. CIET transcriptional signatures unique to the particle condition

Although cocultures amended with GAC or magnetite convert ethanol to methane more rapidly than DIET cocultures, and both particles are capable of temporary electron storage, they share no additional transcriptional signatures with each other beyond the general cocultivation signatures. Nevertheless cells grown by gCIET and mCIET do exhibit unique transcriptional signatures.

In gCIET, three *G. metallireducens* genes (Gmet_3255, Gmet_2326, and Gmet_1071), and 11 *M. barkeri* genes were preferentially expressed relative to each of the other conditions (Table S5). Gmet_3255, predicted to encode a small extracellular protein, was highly expressed in gCIET, 4.6-fold above the particle-free monoculture control and *≥* 2-fold above each of the other four conditions. The adjacent gene, Gmet_3254, encoding the predicted outer membrane protein channel *ompJ*, showed a similar pattern. Its expression was 15.8-fold higher in gCIET than in the particle-free monoculture and *≥* 2-fold higher than in each of the other four conditions. Only the comparison with DIET fell short of significance (padj=0.065). In *G. sulfurreducens*, *ompJ* was required for extracellular electron transfer to Fe(III)- and Mn(IV)-oxides^65^. In our *G. metallireducens,* expression of *ompJ* was higher in the magnetite-amended monoculture and coculture (mCIET) relative to the particle free monoculture (6-fold, and 6.9-fold respectively). Given the role of *ompJ* in Fe(III) respiration, it is striking that *ompJ* expression peaked in GAC-amended cocultures/gCIET, ∼2.3-fold over mCIET.

The most striking response was observed in gCIET-grown *M. barkeri,* and it was linked to carbon and energy metabolism. Cells induced *≥*10 to 40-fold three subunits of the carbon monoxide dehydrogenase/acetyl-CoA synthase complex *cdh2* (*α*: Ga0072459_11681; *ε*: Ga0072459_11680; and *γ*: Ga0072459_11676), while keeping a second locus Cdh1 highly expressed in all six conditions, although roughly twofold lower in gCIET than in any other condition (0.48 to 0.60 of the control for all five measured subunits). This shift coincided with the lower Fpo expression under gCIET. Both complexes, Cdh1 and Cdh2, can either carry acetyl-CoA cleavage during growth on acetate, or run in reverse engaging reduced ferredoxin to reduce CO_2_ to enzyme bound CO. In *Methanosarcina*, a division of labour between the two isoforms has been proposed by some^66^, while others found either isoform sufficient for both directions and differing mainly in regulation by growth state and substrate^67^. The reciprocal shift between Cdh2 (up) and Cdh1 (down) in gCIET indicates that the two isoforms are differentially regulated under this condition, but leaves open whether the two isoforms play different roles in carbon and electron flux, and in which direction Cdh2 operates during gCIET.

A second response in carbon metabolism involved formylmethanofuran dehydrogenases. Genes encoding Fmd complex III were upregulated in gCIET and the GAC monoculture (Section 3.4), whereas a separately encoded molybdenum-type FmdE (Ga0072459_113212), was preferentially expressed in gCIET (3.1-fold vs control). Its role is unknown. Alongside these changes in C-metabolism, *Methanosarcina* specifically upregulated genes involved in membrane transport: two adjacent genes (Ga0072459_112738 and Ga0072459_112739) involved in ATP dependent peptide/Ni transport and one energy coupling permease (Ga0072459_11708). These changes suggest that growth by gCIET, alters how *M. barkeri* processes carbon and imports nutrients.

In mCIET, *G. metallireducens* induced 9 genes while *M. barkeri* induced one: a cobalt/nickel transport system permease (Ga0072459_111182, 12.2-fold relative to the control and 19.7-fold relative to the magnetite monoculture). This cobalt/nickel permease was also shown to be upregulated in DIET versus HIT^27^.

Of the nine upregulated genes in *G. metallireducens*, six were predicted to be in the cell envelope: four in the cytoplasmic membrane (Gmet_0241 - a lipoprotein; Gmet_2460 - a sensor histidine kinase; Gmet_3497 - an ATPase and Gmet_0036 - a hypothetical protein), one in the periplasm (Gmet_2155, a multicopper oxidase) and one in the outer membrane (Gmet_2624, an outer membrane channel). Besides the membrane-bound sensor, a second sensory protein (Gmet_2614) was predicted to be in the cytoplasm where it could detect a soluble signal reaching the cytoplasm from minerals in mCIET. This transcriptional response points to a specific cell envelope adjustment in *G. metallireducens* during mCIET.

In conclusion, we show that gene expression responses to conductive particles extend beyond interspecies electron transfer. In *G. metallireducens* part of the DIET program retained under mCIET and gCIET was also elicited by the conductive materials in monocultures, suggesting that part of the transcriptional response associated with electric syntrophy can arise independently of the methanogenic partner. Exposure to these materials appears to prime cells for electric syntrophy. Interestingly the responses were different across the three different interfaces, GAC in gCIET, magnetite in mCIET and the methanogen itself in particle free DIET. The periplasmic pool was interface dependent and so were the outer membrane PCC clusters while the inner membrane multiheme cytochromes tracked the type of electron acceptor. Based on these results, we propose that *G. metallireducens* engages a modular extracellular electron transfer network in which conduits are recruited according to the accepting interface. Materials alone induced repression of e-pili, but we did not observe repression of extracellular multiheme cytochromes in the presence of conductive materials as reported for *G.sulfurreducens*^26^. The one exception, PccG, was repressed under all conditions including particle-free DIET.

The two partners showed opposite trends of DIET program retention. *G. metallireducens* retained more of its DIET program in gCIET than in mCIET, whereas *M. barkeri* retained most of its DIET program in mCIET, and the least in gCIET. Each material therefore partly displaced the DIET program in the partner it affected most on its own, magnetite in the bacterium and GAC in the archaeon.

Furthermore, against an acetate-grown reference, most genes previously reported as DIET-associated in *M. barkeri*, including the methylases used to argue for increased methanophenazine production during DIET, were not DIET specific. Only a small subset of genes was specific to all cocultivation conditions, one in the bacterium and two in the archaeon, while the two particle modes, gCIET and mCIET, shared no signatures with each other. Each mode instead carried its own set, largest for DIET in both partners, and skewed towards the archaeon under gCIET and towards the bacterium under mCIET. Thus conductive materials do not simply replace the e-pili: they precondition the electron-donating partner, and the material determines whether the methanogen runs a DIET-like program or one of its own.

### 3.6. Environmental implications

Conductive materials are primarily viewed as electron conduits in anaerobic digestion, yet here we show they can prime the syntrophic partners for electron exchange before the interaction begins. Relative to particle-free controls, both materials primed *G. metallireducens* for extracellular electron exchange, magnetite more strongly than GAC, whereas only GAC primed *M. barkeri*. This may explain why *Methanosarcina* is repeatedly reported to be enriched on GAC in anaerobic digesters^68–71^ and methanic sediments^9,12^. The response to conductive materials may depend on how the methanogen acquires extracellular electrons^30,51^. The model organism in our work is a type I *Methanosarcina,* which lacks the multiheme cytochrome MmcA^50^ and takes up cathodic electrons through extracellular G4-RNA at the cell surface^28^. In *M. barkeri* monocultures, GAC altered the expression of genes involved in cell surface remodelling, whereas magnetite had a much smaller effect on its transcriptome. However, magnetite primed the bacterial partner, which is consistent with observations from rice paddy soil enrichments, where (semi)conductive iron minerals made *Geobacter* growth dependent on methanogenesis, while *Methanosarcina* remained abundant whether or not a mineral was present^17,72^. Magnetite can nevertheless favor *Methanosarcina* under conditions beyond those tested in this work. It enriched *Methanosarcinaceae* populations under high ammonia^20^, restored *Methanosarcina* suppressed by competition with sulfate reducers^73^, and enriched type II *Methanosarcina* from sediments^74^. Selecting conductive amendments for anaerobic digestion requires matching the material to the physiology of the resident syntrophic community.

Conductive pili and multiheme c-type cytochrome genes are widespread in digester microbiomes and their presence or high expression has been interpreted as evidence for DIET^69,75^. Our findings challenge the specificity of these indicators. For example, the *pilA* genes, although well expressed in *G. metallireducens* during DIET and both CIET modes, were significantly downregulated relative to a nitrate-grown monoculture, where no interspecies electron transfer occurs. The choice of reference condition was equally consequential for the methanogen. Several putative methanophenazine biosynthesis genes previously considered DIET-specific based on a comparison between DIET and HIT cocultures^27^ were repressed in DIET-grown *M. barkeri* relative to an acetate-grown monoculture. Monoculture references allowed us to distinguish genes highly expressed in the absence of a syntrophic partner from those preferentially expressed during interspecies electron exchange. This distinction is essential for identifying reliable transcriptional markers of electric syntrophy in anaerobic digesters and other methanogenic environments.

Our study identified candidate genes preferentially expressed during individual modes of interspecies electron exchange and a smaller set consistently induced across all coculture modes. These include genes encoding cell surface glycosyltransferases, and redox complexes in *M. barkeri,* and membrane proteins such as OmpJ in *G. metallireducens*. Generating deletion mutants of these candidate genes and comparing their phenotypes in monocultures and in cocultures could help distinguish the structures required for particle attachment from those required for electron exchange between partners. Linking these microbial requirements to material properties could guide the selection of conductive amendments that favor electric syntrophy in anaerobic digesters.

## Data Availability

The sequencing data associated with this manuscript are deposited in the NCBI Sequence Read Archive (SRA) under BioProject accession PRJNA1353087. Raw gene count matrices (Dataset S1), TPM expression matrices (Dataset S2), and complete differential expression results (Tables S3 and S4) are provided in the Supporting Information.

## Acknowledgements

This study was supported by the ERC Grant MIMET (grant no. 101045149) awarded to AER.

